# Embryogenic callus induction and shoot regeneration in two cultivars of pearl millet

**DOI:** 10.64898/2026.12.02.770134

**Authors:** Kota Kambara, Daisuke Tsugama

**Affiliations:** Asian Research Center for Bioresource and Environmental Sciences (ARC-BRES), Graduate School of Agricultural and Life Sciences, The University of Tokyo, 1-1-1 Midori-cho, Nishitokyo-shi, Tokyo 188-0002, Japan

**Keywords:** *Cenchrus americanus*, copper sulfate, embryogenic callus, mature seed, shoot regeneration

## Abstract

Embryogenic callus induction and shoot regeneration are essential steps in developing callus-based plant transformation methods. In pearl millet (*Cenchrus americanus*; syn. *Pennisetum glaucum* (L.) R. Br.), immature zygotic embryos and shoot tips have been used as explants, but collecting and preparing these tissues can be labor-intensive. Mature seeds have also been used as explants and can simplify explant preparation in pearl millet. However, a protocol using intact mature seeds involved repeated callus transfers before shoot induction, increasing the time and labor involved in the tissue culture. In addition, it remains unclear which supplements in callus induction media promote embryogenic callus formation and subsequent shoot regeneration in pearl millet. To address these challenges, we compared 11 callus induction media using excised mature embryos of Tifleaf 3 and evaluated the selected media with excised mature embryos of ADR300 and intact mature seeds of both cultivars. Among the media tested, a medium containing copper sulfate, maize REGENERATION FACTOR1 peptide, and casamino acids showed the highest mean shoot regeneration efficiency (441.7%) for calli derived from excised mature embryos of Tifleaf 3. With this medium, mean shoot regeneration efficiencies were 216.7% for Tifleaf 3 intact mature seeds and 229.8% and 196.4% for ADR300 excised mature embryos and intact mature seeds, respectively. In both cultivars, embryogenic calli from either explant type produced shoots after a single subculture. These findings establish a less labor-intensive tissue culture system for two pearl millet cultivars and indicate the potential utility of copper sulfate during callus induction.

## Introduction

Pearl millet (*Cenchrus americanus*, syn. *Pennisetum glaucum* (L.) R. Br.) is an important food and forage crop mainly grown in semi-arid regions. Embryogenic callus induction and subsequent shoot regeneration are key steps in developing callus-based plant transformation methods.

In pearl millet, immature zygotic embryos (Oldach et al. 2001) and excised shoot tips (Jha et al. 2009) have been used as explants for embryogenic callus induction and subsequent shoot regeneration. Preparing these explants involves collecting tissues at an appropriate developmental stage or dissecting seedlings. Mature seeds can be stored until needed, allowing explants to be prepared without collecting fresh tissue at a specific developmental stage. Using intact mature seeds also eliminates the need for embryo excision.

Although mature seed-derived explants have also been used in pearl millet, previous protocols have several limitations. In a protocol using intact mature seeds, calli became embryogenic after three to four subcultures and were transferred to shoot regeneration medium approximately 13 weeks after culture initiation (Jha et al. 2009). These repeated transfers made culture maintenance more labor-intensive. In another study, several concentrations of 2,4-D were tested for callus induction from mature embryos (Arockiasamy et al. 2006). However, it remains unclear which supplements in the callus induction medium can improve embryogenic callus formation or subsequent shoot regeneration from mature seed-derived explants.

In this study, we aimed to identify a callus induction medium suitable for embryogenic callus formation and subsequent shoot regeneration and to develop a simpler, less labor-intensive tissue culture protocol using intact mature seeds. We focused on two pearl millet cultivars, Tifleaf 3 and ADR300, for which seeds were commercially available and for which no tissue culture studies have previously been reported. To evaluate the effects of medium composition, we first compared 11 callus induction media using excised mature embryos of Tifleaf 3. We then tested the selected media using excised mature embryos of ADR300 and intact mature seeds of both cultivars.

## Materials and methods

### Plant materials

Mature seeds of the pearl millet cultivars Tifleaf 3 and ADR300 (marketed as “Nemaretto” in Japan) were obtained from Hancock Farm & Seed Company (Dade City, FL, USA) and Snow Brand Seed Co., Ltd. (Sapporo, Hokkaido, Japan), respectively. Seeds of both cultivars were immersed in 70% (v/v) ethanol for 1 min and then treated for 30 min with a solution containing 50% (v/v) commercial sodium hypochlorite stock solution (FUJIFILM Wako Pure Chemical Corporation, Osaka, Japan) and 0.05% (v/v) Tween-20. For ADR300, the solution also contained 0.05% (v/v) Silwet L-77. The seeds were then rinsed three times with sterile water. For embryo excision, surface-sterilized seeds of both cultivars were soaked in water for 3 h to soften them. The embryos were then excised with a scalpel as shown in Supplementary Figure S1.

### Embryogenic callus induction

Excised mature embryos of Tifleaf 3 were cultured on 11 pearl millet callus induction media (PCIM1–PCIM11), and intact mature seeds of Tifleaf 3 were cultured on PCIM8. For ADR300, both explant types were cultured on PCIM6 and PCIM8. Each 90 × 15 mm plastic Petri dish (AS ONE Corporation, Osaka, Japan) contained 25 ml of medium and 15–25 explants were placed on the medium. Excised mature embryos were placed with the scutellum side facing the medium, and intact mature seeds were placed with the embryo side facing up (Supplementary Figure S1). All media contained 4.6 g l^−1^ Murashige and Skoog (MS) basal salts (FUJIFILM Wako Pure Chemical Corporation), 1× MS vitamins (Murashige and Skoog 1962), 15 g l^−1^ sucrose, 15 g l^−1^ sorbitol, and Plant Preservative Mixture (PPM; Plant Cell Technology, Washington, DC, USA). The PPM concentration was 0.05% (v/v) for Tifleaf 3 and 0.2% (v/v) for ADR300. The media were adjusted to pH 5.8 with KOH and solidified with 4 g l^−1^ gellan gum (Gelrite; FUJIFILM Wako Pure Chemical Corporation). To assess the effect of 2,4-D concentration on embryogenic callus induction and subsequent shoot regeneration, we compared PCIM1 and PCIM2, which differed only in 2,4-D concentration (2 and 5 mg l^−1^, respectively). All media used to test the additional supplements (PCIM3–PCIM11) contained 5 mg l^−1^ 2,4-D. The concentrations of casamino acids, tryptophan, maize REGENERATION FACTOR1 (ZmREF1) peptide, and CuSO_2_·5H_2_O (copper sulfate) added to each medium are listed in Table 1. In rice, casamino acids have been used in callus induction media (Saika and Toki 2010), and tryptophan was reported to promote embryogenic callus formation in some cultivars (Siriwardana and Nabors 1983). Copper sulfate was tested because higher copper sulfate concentrations were reported to improve plant regeneration in kodo and finger millets (Kothari-Chajer et al. 2008). ZmREF1 was tested because it was reported to enhance shoot regeneration in maize (Yang et al. 2024). The ZmREF1 peptide was synthesized by GenScript Japan Inc. (Tokyo, Japan) based on the amino acid sequence reported in Yang et al. (2024). The peptide was added to the medium indicated in Table 1 at a final concentration of 0.1 nM after autoclaving. The explants were cultured at 28°C in darkness. White, compact calli were classified as embryogenic. After four weeks of culture, residual seed tissue, shoots, and soft, translucent callus-like tissue were removed. The remaining tissue, including the embryogenic calli, was transferred to fresh medium of the same composition. Seven weeks after culture initiation (three weeks after the subculture), the embryogenic callus induction rate was determined for each plate as the percentage of explants that had produced embryogenic callus.

**Table 1.** Composition of callus induction media for pearl millet.

| Medium | 2,4-D (mg l<sup>-1</sup>) | Casamino acids (mg l<sup>-1</sup>) | Tryptophan (mg l<sup>-1</sup>) | ZmREF1 (nM) | CuSO□·5H□O (mg l<sup>-1</sup>) |
|---|---|---|---|---|---|
| PCIM1 | 2 | 0 | 0 | 0 | 0 |
| PCIM2 | 5 | 0 | 0 | 0 | 0 |
| PCIM3 | 5 | 300 | 0 | 0 | 0 |
| PCIM4 | 5 | 0 | 50 | 0 | 0 |
| PCIM5 | 5 | 0 | 0 | 0.1 | 0 |
| PCIM6 | 5 | 0 | 0 | 0 | 0.6 |
| PCIM7 | 5 | 0 | 50 | 0.1 | 0.6 |
| PCIM8 | 5 | 300 | 0 | 0.1 | 0.6 |
| PCIM9 | 5 | 300 | 50 | 0 | 0.6 |
| PCIM10 | 5 | 300 | 50 | 0.1 | 0 |
| PCIM11 | 5 | 300 | 50 | 0.1 | 0.6 |

All media contained Murashige and Skoog (MS) basal salts, MS vitamins, 15 g l<sup>-1</sup> sucrose, and 15 g l<sup>-1</sup> sorbitol. Plant Preservative Mixture (PPM) was added at 0.05% (v/v) for Tifleaf 3 and 0.2% (v/v) for ADR300.

### Shoot regeneration

Seven weeks after culture initiation, embryogenic calli were transferred to 90 × 20 mm plastic Petri dishes (AS ONE Corporation), each containing 40 ml of shoot induction medium (SIM). The SIM contained 4.6 g l^−1^ MS basal salts, 1× MS vitamins, 30 g l^−1^ sucrose, 300 mg l^−1^ casamino acids, 2 mg l^−1^ 6-benzylaminopurine (BAP), 2 mg l^−1^ thidiazuron (TDZ), and 4 g l^−1^ gellan gum. The pH was adjusted to 5.8 with KOH. TDZ was added to the medium after autoclaving. The embryogenic calli transferred to the SIM were cultured at 28°C under a 12-h light/12-h dark photoperiod for one month. Shoot regeneration efficiency was calculated for each plate by dividing the total number of regenerated shoots by the number of embryogenic calli transferred to the SIM and multiplying by 100. For rooting, shoots regenerated from calli induced on PCIM8 from intact mature seeds of Tifleaf 3 and ADR300 were transferred to rooting medium and cultured for two weeks. The rooting medium contained 2.3 g l^−1^ MS basal salts, 1× MS vitamins, 30 g l^−1^ sucrose, and 4 g l^−1^ gellan gum. The pH was adjusted to 5.8 with KOH.

## Results

### Comparison of callus induction media with excised mature embryos of Tifleaf 3

To identify a medium suitable for embryogenic callus induction and subsequent shoot regeneration, we cultured embryos excised from mature seeds of Tifleaf 3 on 11 callus induction media (PCIM1–PCIM11). The media differed in 2,4-D concentration (2 or 5 mg l^−1^) and in the combination of casamino acids, tryptophan, ZmREF1 peptide, and copper sulfate (Table 1).

After four weeks of culture, white, compact calli were observed (Figure 1A). These calli were identified as embryogenic based on their morphological similarity to embryogenic calli described in previous pearl millet studies (O’Kennedy et al. 2004; Jha et al. 2009). Embryogenic callus induction rates were assessed three weeks after the subculture to allow callus proliferation. The mean embryogenic callus induction rates were 6.3% on PCIM1 (containing 2 mg l^−1^ 2,4-D) and 3.6% on PCIM2 (containing 5 mg l^−1^ 2,4-D) (Figure 1B). The four media (PCIM3–PCIM6) supplemented individually with casamino acids, tryptophan, ZmREF1 peptide, or copper sulfate did not differ significantly from PCIM2 in embryogenic callus induction rate (Figure 1B). The three highest mean embryogenic callus induction rates were observed on PCIM11 (20.4%), PCIM9 (19.0%), and PCIM10 (18.3%). The embryogenic callus induction rates on these media were significantly higher than that on PCIM2 (Figure 1B). All three media contained both casamino acids and tryptophan (Table 1).

**Figure 1.**
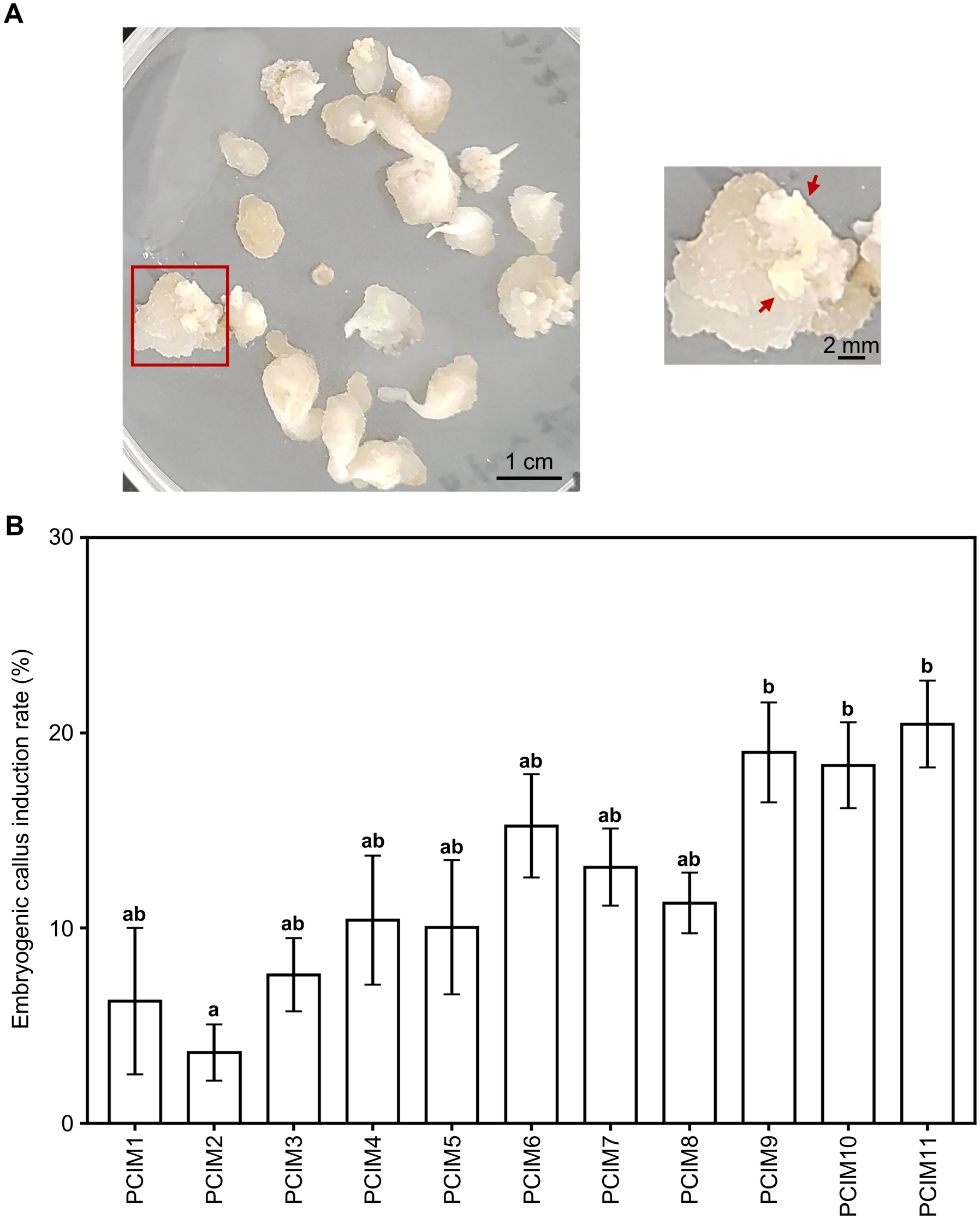
Embryogenic callus induction in pearl millet cultivar Tifleaf 3. (A) Representative images of embryogenic calli induced from excised mature embryos of Tifleaf 3 after four weeks of culture on PCIM11. The right panel shows a magnified view of the boxed region in the left panel. Arrows indicate embryogenic calli. (B) Embryogenic callus induction rates for excised mature embryos cultured on 11 callus induction media. The embryogenic callus induction rate was calculated as the percentage of explants that produced embryogenic calli, assessed three weeks after transfer to fresh medium. Bars show means ± SE. Each plate was treated as an independent replicate. The numbers of plates were 4, 7, 8, 6, 7, 5, 7, 8, 10, 9, and 10 for PCIM1 through PCIM11, respectively. Pairwise comparisons were performed using likelihood-ratio tests based on negative binomial regression, and *P* values were adjusted for multiple comparisons using Holm’s method. Treatments that do not share a letter differ significantly (adjusted *P* < 0.05).

To compare the effects of the 11 callus induction media on subsequent shoot regeneration, we transferred embryogenic calli from each medium to the same SIM. Some embryogenic calli produced multiple shoots on the SIM (Figure 2A). Calli induced on PCIM2–PCIM9 and PCIM11 produced shoots, whereas those induced on PCIM1 and PCIM10 produced no shoots (Figure 2B). Calli induced on PCIM8 had the highest mean shoot regeneration efficiency (441.7%), followed by those induced on PCIM9 (334.6%) and PCIM6 (270.0%) (Figure 2B). All three media were supplemented with copper sulfate (Table 1). Calli induced on PCIM4 (PCIM2 supplemented with tryptophan alone) showed a mean shoot regeneration efficiency of 6.7%, which was significantly lower than that of calli induced on PCIM2. Calli induced on PCIM11 (PCIM10 supplemented with copper sulfate) showed a mean shoot regeneration efficiency of 188.0%, which was significantly higher than the 0% on PCIM10 (Figure 2B). These results suggest that tryptophan reduces subsequent shoot regeneration, whereas copper sulfate enhances it.

**Figure 2.**
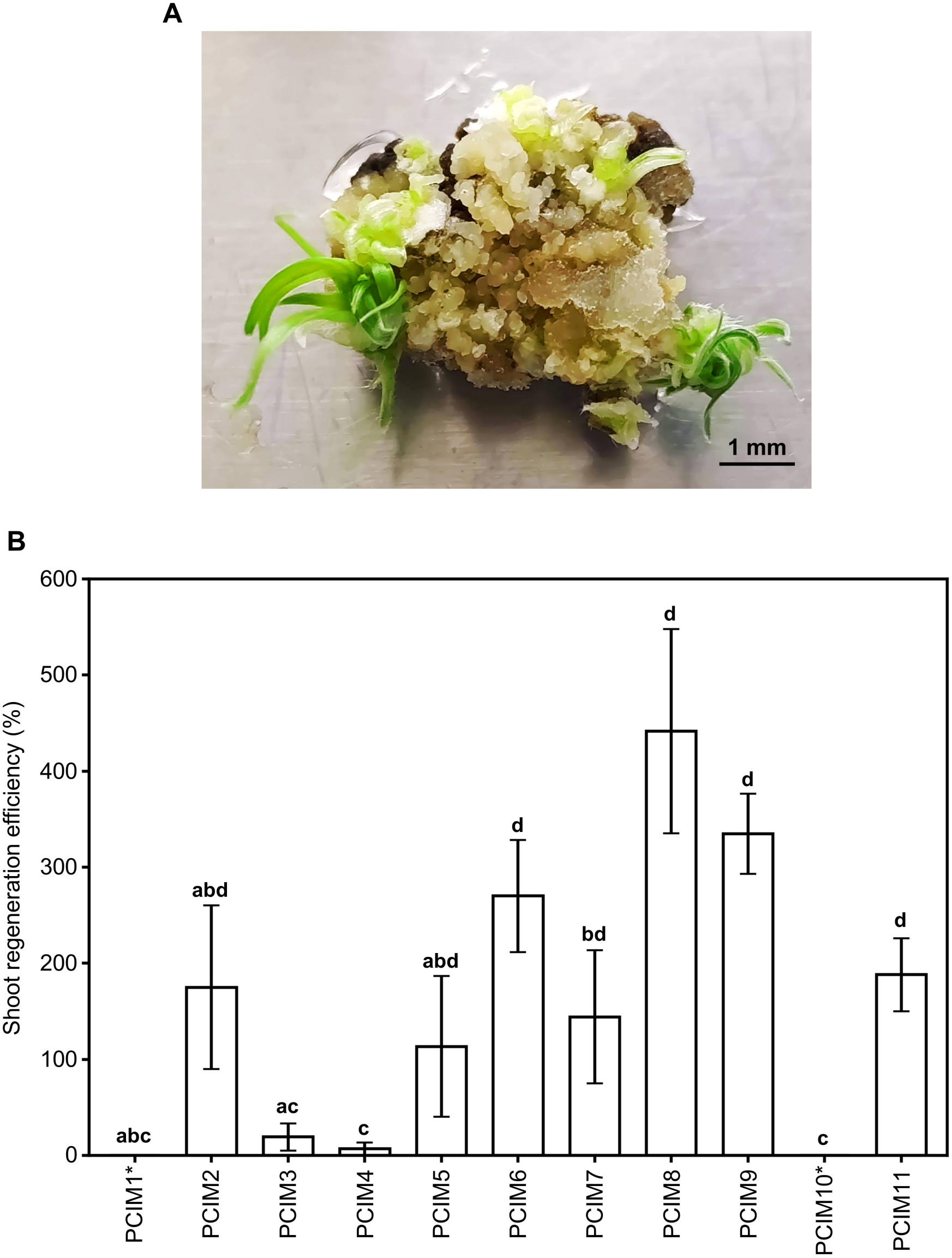
Shoot regeneration in pearl millet cultivar Tifleaf 3. (A) Representative image of shoots regenerated after one month of culture on the shoot induction medium (SIM). The embryogenic calli were induced from excised mature embryos of Tifleaf 3 on PCIM11. (B) Shoot regeneration efficiency of embryogenic calli induced from excised mature embryos on 11 callus induction media. Shoot regeneration efficiency was calculated for each plate by dividing the total number of regenerated shoots by the number of embryogenic calli transferred to SIM and multiplying by 100. Each plate was treated as an independent replicate. Bars show means ± SE. The numbers of plates were 2, 4, 7, 5, 6, 5, 7, 8, 9, 9, and 10 for PCIM1 through PCIM11, respectively. Asterisks indicate that no shoots were regenerated from calli induced on PCIM1 or PCIM10 (0% shoot regeneration efficiency). Pairwise comparisons were performed using likelihood-ratio tests based on negative binomial regression, and *P* values were adjusted for multiple comparisons using Holm’s method. Treatments that do not share a letter differ significantly (adjusted *P* < 0.05).

### Comparison of intact mature seeds and excised mature embryos in Tifleaf 3 and ADR300

Because embryogenic calli derived from excised mature embryos of Tifleaf 3 showed the highest mean shoot regeneration efficiency after induction on PCIM8, we next cultured intact mature seeds of Tifleaf 3 on PCIM8. After four weeks of culture, embryogenic calli were observed on intact mature seeds. Three weeks after subculture, the mean embryogenic callus induction rate for intact mature seeds was 8.9%, with no significant difference from that for excised mature embryos (Figure 3A). Mean shoot regeneration efficiency was 216.7% for calli derived from intact mature seeds, with no significant difference from that of calli derived from excised mature embryos (Figure 3B). Root formation was observed after two weeks on the rooting medium in cultures derived from intact mature seeds (Supplementary Figure S2). These results indicate that embryogenic calli capable of shoot regeneration can also be induced from intact mature seeds of Tifleaf 3 on PCIM8.

**Figure 3.**
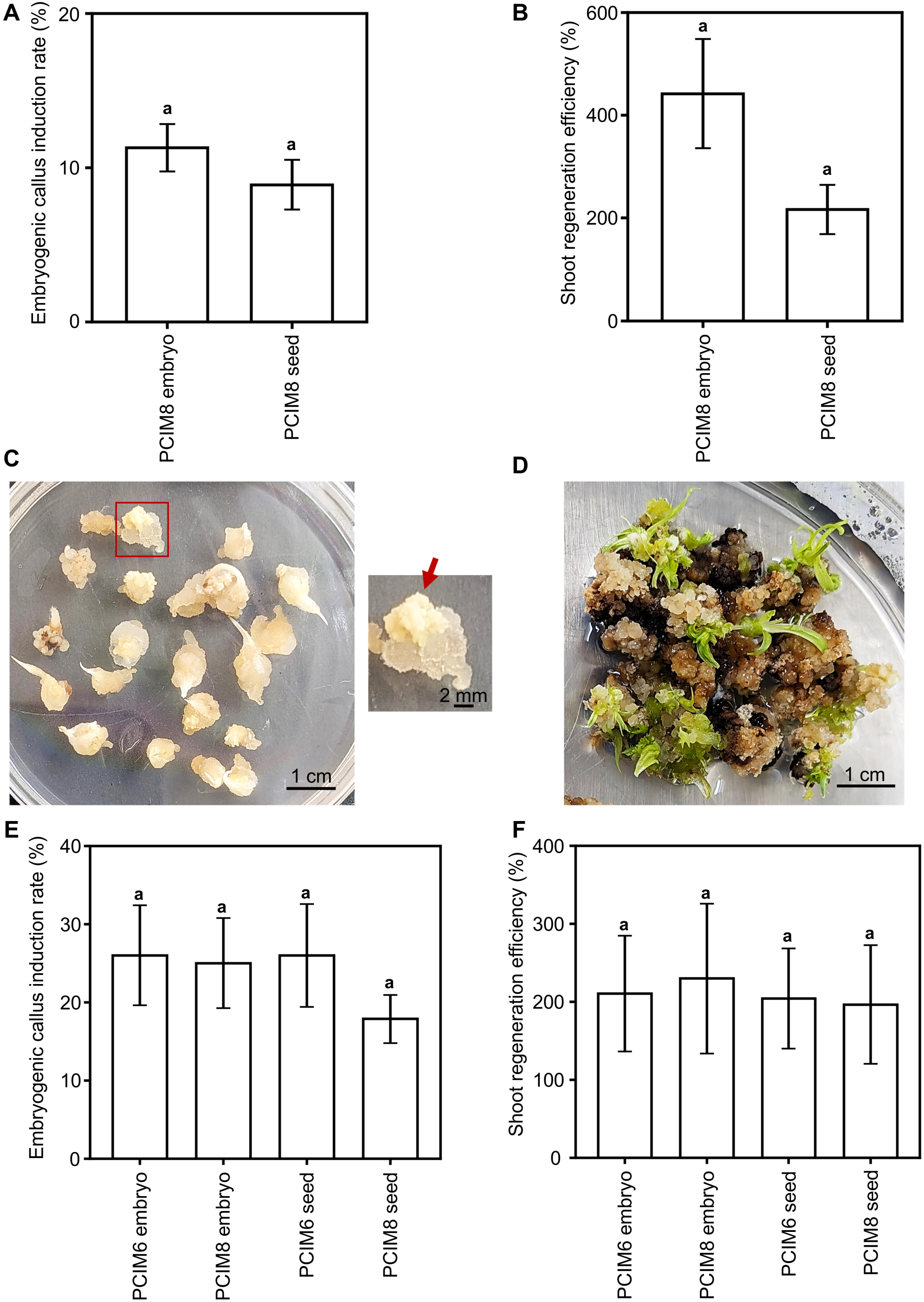
Embryogenic callus induction and shoot regeneration from excised mature embryos and intact mature seeds of Tifleaf 3 and ADR300. (A) Embryogenic callus induction rates for excised mature embryos (“PCIM8 embryo”) and intact mature seeds (“PCIM8 seed”) of Tifleaf 3 cultured on PCIM8 (8 and 9 plates, respectively). The data for “PCIM8 embryo” are also shown in Figure 1B. (B) Shoot regeneration efficiency of embryogenic calli induced on PCIM8 from the two Tifleaf 3 explant types (8 plates per group). The data for “PCIM8 embryo” are also shown in Figure 2B. (C) Representative images of embryogenic calli induced from ADR300 excised mature embryos after four weeks of culture on PCIM6. The right panel shows a magnified view of the boxed region in the left panel. Arrows indicate embryogenic calli. (D) Representative image of shoots regenerated after one month of culture on the shoot induction medium (SIM). The embryogenic calli were induced from ADR300 excised mature embryos on PCIM6. (E) Embryogenic callus induction rates for excised mature embryos (“PCIM6 embryo” and “PCIM8 embryo”) and intact mature seeds (“PCIM6 seed” and “PCIM8 seed”) of ADR300 cultured on PCIM6 or PCIM8. (F) Shoot regeneration efficiency of embryogenic calli induced from the ADR300 explants on PCIM6 or PCIM8. In both (E) and (F), there were 5, 4, 5, and 7 plates for “PCIM6 embryo”, “PCIM8 embryo”, “PCIM6 seed”, and “PCIM8 seed”, respectively. In (A) and (E), the embryogenic callus induction rate was calculated as the percentage of explants that produced embryogenic calli, assessed three weeks after the subculture. In (B) and (F), shoot regeneration efficiency was calculated for each plate by dividing the total number of regenerated shoots by the number of embryogenic calli transferred to SIM and multiplying by 100. In all bar plots, bars show means ± SE, and each plate was treated as an independent replicate. Pairwise comparisons were performed using likelihood-ratio tests based on negative binomial regression, and *P* values were adjusted for multiple comparisons using Holm’s method. Treatments that do not share a letter differ significantly (adjusted *P* < 0.05).

To assess whether PCIM8 could also be used for ADR300, we tested it with excised mature embryos and intact mature seeds of ADR300. We also tested PCIM6, which had a simpler medium composition and yielded the third-highest mean shoot regeneration efficiency in Tifleaf 3. On both media, embryogenic calli were obtained four weeks after culture initiation (Figure 3C). These calli produced shoots after transfer to the SIM (Figure 3D). In cultures initiated from intact mature seeds on PCIM8, root formation was observed after two weeks on the rooting medium (Supplementary Figure S2). On PCIM6, the mean embryogenic callus induction rate was 26.0% for each explant type. On PCIM8, the mean embryogenic callus induction rates were 25.0% for excised mature embryos and 17.9% for intact mature seeds (Figure 3E). After transfer to the SIM, calli induced on PCIM6 from excised mature embryos and intact mature seeds showed mean shoot regeneration efficiencies of 210.4% and 203.9%, respectively. Mean shoot regeneration efficiencies for calli induced on PCIM8 from excised mature embryos and intact mature seeds were 229.8% and 196.4%, respectively (Figure 3F). For both media, neither embryogenic callus induction rate nor shoot regeneration efficiency differed significantly between intact mature seeds and excised mature embryos. For each explant type, neither embryogenic callus induction rate nor shoot regeneration efficiency differed significantly between PCIM6 and PCIM8 (Figure 3E, F). PCIM6 thus offers a simpler alternative to PCIM8 for callus induction in ADR300, as it lacks both casamino acids and the ZmREF1 peptide. Together, these results indicate that intact mature seeds of both Tifleaf 3 and ADR300 can yield embryogenic calli that produce shoots after a single subculture followed by transfer to the SIM.

## Discussion

In this study, we established a tissue culture system for embryogenic callus induction and subsequent shoot regeneration in two pearl millet cultivars, Tifleaf 3 and ADR300, for which no such system had previously been reported. Tifleaf 3 is a commercial forage hybrid grown in the United States (Hanna et al. 1997; Serba et al. 2017), whereas ADR300 is cultivated as a cover crop following soybean harvest in Brazil (Gonzalez et al. 2026) and has also been evaluated for forage production in southern Japan (Ishigaki et al. 2024). Our results provide a basis for developing transformation methods for pearl millet cultivars already used in agricultural production.

From intact mature seeds of both Tifleaf 3 and ADR300, we induced embryogenic calli and subsequently regenerated shoots from these calli (Figure 3). A previous protocol using intact mature seeds involved repeated transfers of calli to fresh medium before shoot regeneration (Jha et al. 2009). In our protocol, embryogenic calli were observed four weeks after culture initiation, and a single subculture before transfer to the SIM was sufficient for shoot regeneration. Future studies could test whether this simpler, less labor-intensive tissue culture protocol can also be used to regenerate shoots from intact mature seeds of other pearl millet cultivars.

In Tifleaf 3, embryogenic callus induction rates were significantly higher on PCIM9–PCIM11 than on PCIM2, and all three media contained both casamino acids and tryptophan (Figure 1B). Adding tryptophan alone to PCIM2 (PCIM4) did not significantly affect the embryogenic callus induction rate, but calli induced on PCIM4 showed significantly lower shoot regeneration efficiency than those induced on PCIM2 (Figure 2B). Tryptophan is a precursor of indole-3-acetic acid (IAA) (Mashiguchi et al. 2011) and has been reported to promote embryogenic callus formation in some rice cultivars (Siriwardana and Nabors 1983). In Arabidopsis, shoot regeneration from root-derived calli was reduced when *YUCCA4*, which encodes an enzyme involved in IAA biosynthesis, was ectopically expressed (Meng et al. 2017). Together, these observations raise the possibility that tryptophan supplementation altered IAA levels during callus induction, thereby reducing subsequent shoot regeneration efficiency in calli induced on PCIM4. Measuring IAA levels in calli induced with and without added tryptophan could help clarify how tryptophan influences embryogenic callus induction and subsequent shoot regeneration.

The three highest mean shoot regeneration efficiencies in Tifleaf 3 were observed for calli induced on PCIM8, PCIM9, and PCIM6, all of which were supplemented with copper sulfate (Figure 2B). Supplementing PCIM10 with copper sulfate (PCIM11) increased the mean shoot regeneration efficiency from 0% to 188.0% (Figure 2B). These results suggest that addition of copper sulfate to the callus induction medium can improve subsequent shoot regeneration in Tifleaf 3. In barley, addition of copper sulfate to the callus induction medium improved shoot regeneration (Bartlett et al. 2008). Higher copper sulfate concentrations were also reported to improve plant regeneration in kodo and finger millets (Kothari-Chajer et al. 2008). In Arabidopsis, copper is required for high-affinity ethylene binding by ETHYLENE RECEPTOR 1 (ETR1) (Rodríguez et al. 1999), and ethylene was reported to influence shoot regeneration from callus in barley (Jha et al. 2007). These findings suggest that copper supplementation could alter ethylene perception or signaling in pearl millet callus, thereby influencing subsequent shoot regeneration.

In addition to copper sulfate, PCIM8 contained casamino acids and the ZmREF1 peptide. In Tifleaf 3, adding either casamino acids or the ZmREF1 peptide alone to PCIM2 did not significantly affect embryogenic callus induction rate or shoot regeneration efficiency (Figures 1B and 2B). For both excised mature embryos and intact mature seeds of ADR300, these two measures did not differ significantly between PCIM8 and PCIM6, which lacked casamino acids and the ZmREF1 peptide (Figure 3E, F). Thus, under the conditions tested here, the effects of casamino acids and the ZmREF1 peptide remain unclear. Testing these supplements at a wider range of concentrations and in more combinations could help clarify their effects.

In conclusion, we established a tissue culture system for embryogenic callus induction and subsequent shoot regeneration from intact mature seeds in at least two pearl millet cultivars. Our results suggest that copper sulfate supplementation during callus induction can improve subsequent shoot regeneration. These findings provide a basis for developing a simple transformation method for pearl millet.

## Author Contribution

All authors contributed to the study conception and design. Data collection and analysis were performed by K.K. and D.T. The first draft of the manuscript was written by K.K., and all authors commented on previous versions of the manuscript. All authors read and approved the final manuscript.

## Description of supplementary files

Supplementary Figure S1. Preparation and orientation of pearl millet explants on callus induction medium. Supplementary Figure S2. Root formation in cultures derived from intact mature seeds of Tifleaf 3 and ADR300.

## Abbreviations

2,4-D: 2,4-dichlorophenoxyacetic acid
BAP: 6-benzylaminopurine
IAA: indole-3-acetic acid
MS: Murashige and Skoog
PPM: Plant Preservative Mixture
SIM: shoot induction medium
TDZ: thidiazuron
ZmREF1: maize REGENERATION FACTOR1

