## Supplementary Figures for "Embryogenic callus induction and shoot regeneration in two cultivars of pearl millet"

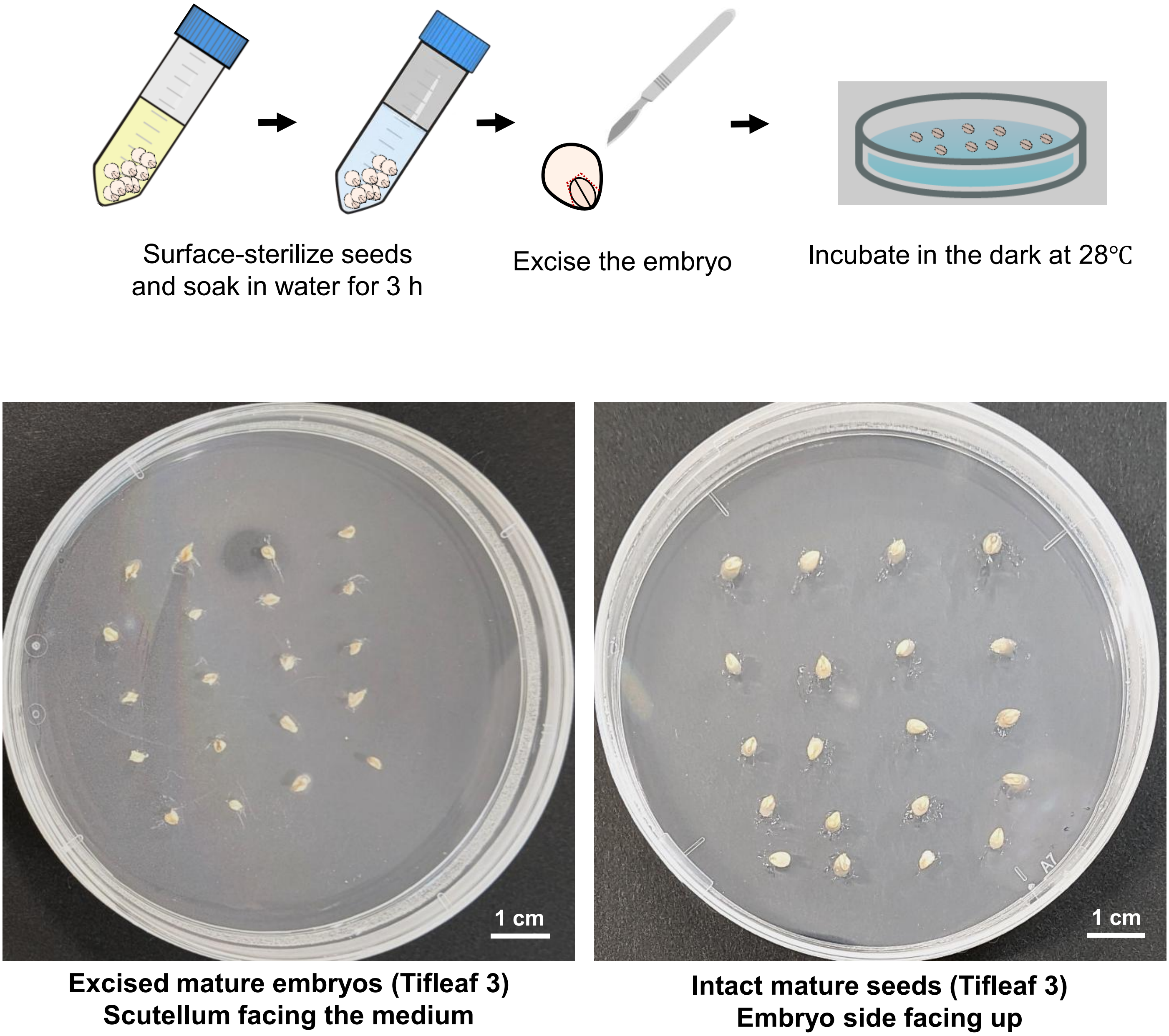


**Supplementary Figure S1. Preparation and orientation of pearl millet explants on callus induction medium.** The upper panel shows a schematic of the preparation and culture of excised mature embryos. Surface-sterilized seeds were soaked in water for 3 h, and the embryos were excised with a scalpel. Excised mature embryos were placed with the scutellum facing the medium (lower left), and intact mature seeds were placed with the embryo side facing up (lower right). Both explant types were incubated at 28℃ in the dark.

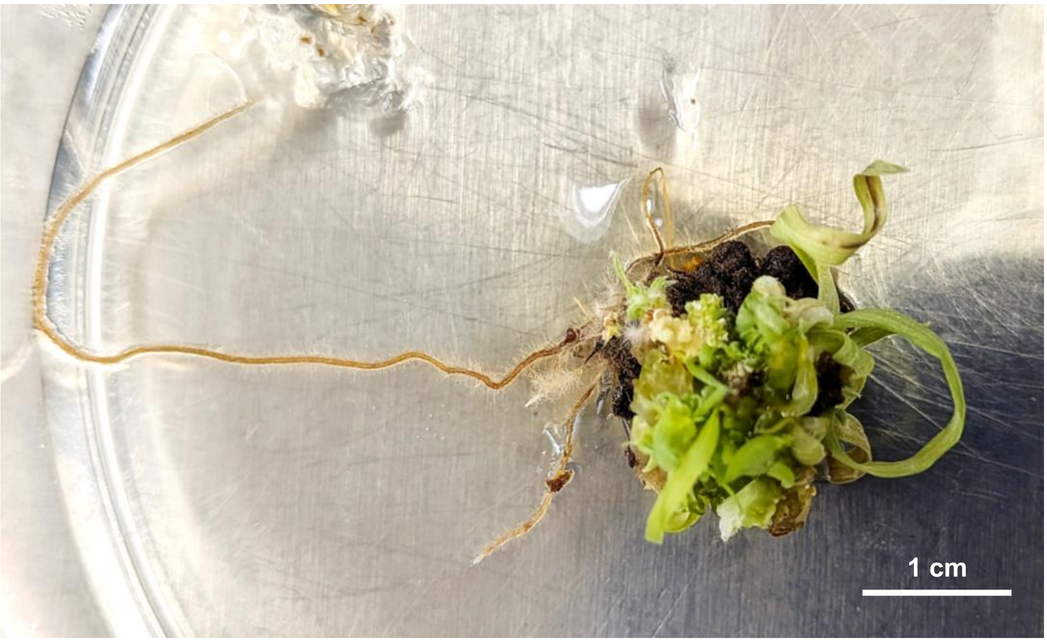


**Root formation after 2 weeks on rooting medium (Tifleaf 3)**

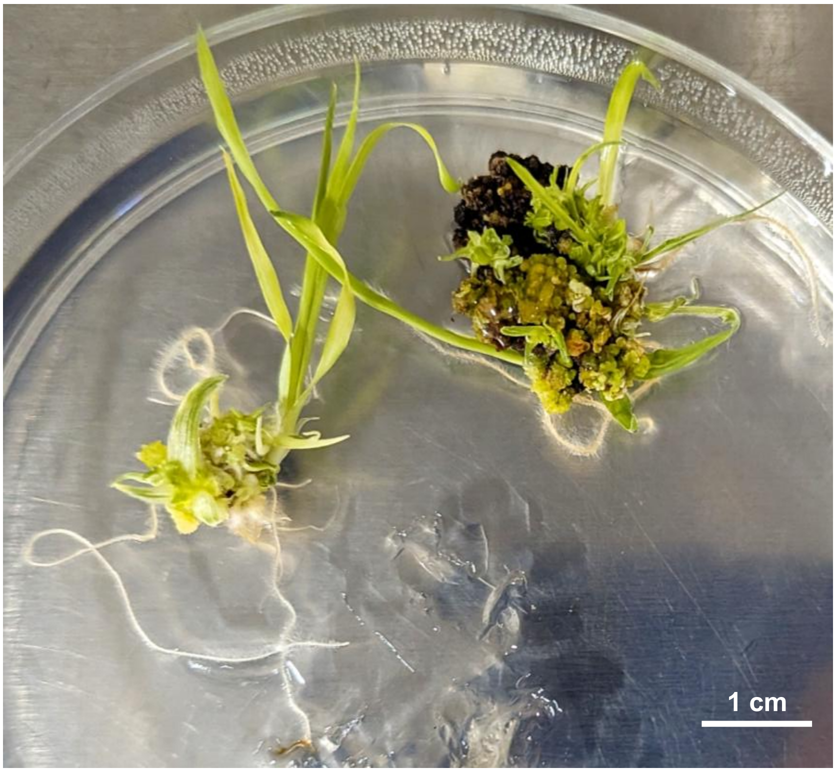


**Root formation after 2 weeks on rooting medium (ADR300)**

**Supplementary Figure S2. Root formation in cultures derived from intact mature seeds of Tifleaf 3 and ADR300.**
Representative images showing Tifleaf 3 (upper panel) and ADR300 (lower panel) after two weeks on the rooting medium. For both cultivars, calli were induced from intact mature seeds on PCIM8 and subsequently cultured on the shoot induction medium before the rooting step.
